# Biomechanical function of cranial sutures in headbutting goats

**DOI:** 10.64898/2026.12.02.770980

**Authors:** Ananth Srinivas, Connor J. Moody, Nicole L. Ackermans

## Abstract

Headbutting bovids present a unique model for studying the biomechanical strategies underlying cranial impact distribution. Repeated high-force impacts present a risk of brain injury, making cranial adaptations important for impact mitigation. While previous research has focused on horns, horn cores, and frontal sinuses, the contribution of cranial sutures to whole-skull load distribution remains under-appreciated. Juvenile and female bovids with diminutive horns also headbutt frequently, suggesting horns are not the only structures involved. Using finite element analysis of a domestic goat (*Capra hircus*) skull, we tested whether suture presence alters strain magnitude and distribution, and whether progressive fusion reduces sutural capacity to redistribute impact loads. Patent, partially fused, and fully fused suture models were subjected to bilateral, unilateral, and frontal loads. Patent sutures increased strain magnitudes but distributed deformation more broadly, with effects greatest under unilateral loading. Although sutures comprised only 8.47 percent skull volume, they contained 22 to 43 percent total strain energy. Sutures moderated, but did not eliminate neurocranial loading, altering its magnitude and spatial distribution. While horns and horn sheaths may also contribute to impact mitigation, our study provides broader insights into headbutting biomechanics and challenges the view that impact protection in bovids is dominated solely by horns.

## Introduction

Headbutting provides a compelling system for studying how biological structures redistribute high-magnitude loads during repeated impacts. High-impact head collisions occur across a diversity of vertebrates **(Panagiotopoulou *et al*. 2016; Vander Linden and Dumont 2019; Burslem *et al*. 2026; Tobiansky *et al*. 2026)**. Among these, caprine bovids, including goats (*Capra*), sheep (*Ovis*), and muskoxen (*Ovibos*), routinely engage in headbutting behaviours during social interactions, competition, reproduction, and play **(Schaffer 1968; Geist 1971)**. Repeated head impacts impose substantial mechanical demands on the skull and surrounding soft tissues, including the brain and meninges **(Tobiansky *et al*. 2021; Beatty *et al*. 2026)**, and may impose strong selective pressures on cranial structures that redistribute these loads to avoid localized stress concentrations associated with bone fracture or brain injury. The anatomical and physiological challenge of accommodating these repeated impacts has spurred a long-standing interest in how these animals withstand impact without catastrophic failure **(Ackermans *et al*. 2021)**. Numerous hypotheses have been proposed to explain how bovids might accommodate the mechanical demands caused by headbutting, often focusing on different cranial structures as potential mechanisms for absorbing or redistributing impact forces **(Gresswell 1889; Schaffer 1968; Geist 1971)** (Figure 1). For a comprehensive review of the historical and contemporary ideas surrounding brain injury and impact mitigation in head-hitting animals, readers are referred to Ackermans et al. (2025) **(Ackermans 2025)**.

**Figure 1.**
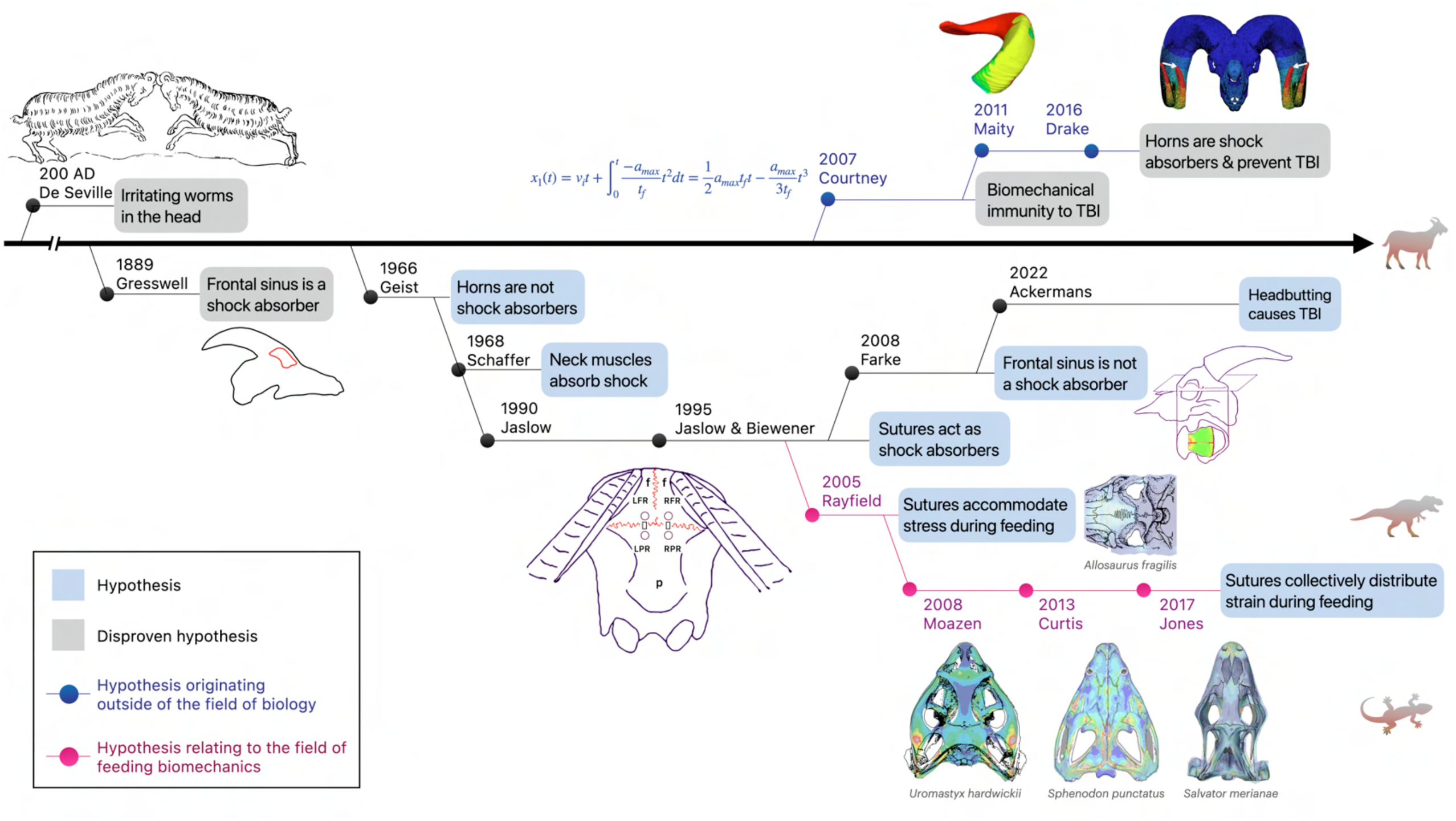
Timeline of major hypotheses and research on impact mitigation in headbutting bovids and cranial suture function under impact and feeding loads. Modified from Ackermans (2025) **(Ackermans 2025)**. All other images modified and attributed to their respective authors

One of the proposed structures contributing to impact mitigation is cranial sutures, the composite joints between skull bones, composed of interdigitating edges of bones, linked together by a compliant collagen-fibre interface **(Kokich 1986)**. The reduced stiffness of sutural tissue relative to bone allows these joints to maintain structural cohesion while accommodating deformation, facilitating load transfer, energy dissipation, and mechanical adaptability during growth and functional loading **(Jaslow 1990)**. Cranial sutures are typically unfused, or patent, earlier in life, and may become progressively interdigitated with age, and in some taxa or cranial regions, fuse partially or completely over time, altering their mechanical behaviour **(Herring 2008)**. Experimental work in goats by Jaslow and Biewener (1995) **(Jaslow and Biewener 1995)** used in vitro strain-gauge recordings in excised skulls under simulated impact loading to demonstrate that principal strains decreased markedly across sutures, while sutural strains greatly exceeded those of the adjacent bone, interpreting a shock-absorbing role during impact. Subsequent biomechanical studies in other vertebrates have reinforced this view, suggesting that sutures alter strain magnitudes and patterns, and redistribute stresses across the skull during feeding **(Rayfield 2005; Kupczik *et al*. 2007; Moazen *et al*. 2008; Curtis *et al*. 2013; Jones *et al*. 2017)** (Figure 1). Farke (2008) **(Farke 2008)** further tested the long-standing hypothesis that frontal sinuses function as shock absorbers in headbutting goats **(Gresswell 1889)**, finding only limited support and arguing that keratinous horn sheaths and cranial sutures are more important than sinuses alone for absorbing blows to the head. Despite this strong experimental and modelling evidence, several engineering-driven studies instead emphasise horns and horn sheaths as the dominant shock-mitigating structures in bovids, often simplifying or omitting cranial sutures in favour of horn geometry and material properties **(Courtney and Courtney 2007; Maity and Tekalur 2011; Drake *et al*. 2016; Johnson *et al*. 2017; Aguirre *et al*. 2020; Fuller and Donahue 2021; Johnson *et al*. 2021; Fuller *et al*. 2023; Donahue *et al*. 2024; Persons *et al*. 2024; Ackermans 2025)** (Figure 1). However, the persistence of headbutting without catastrophic failure among dehorned individuals, juveniles, and females across bovids suggests that horns alone cannot account for impact tolerance **(Geist 1971; McClelland 1991; Toinon *et al*. 2022; Schmitt *et al*. 2026; Yarar *et al*. 2026)**. This horn-centric perspective has fostered the assumption that headbutting bovids are largely resistant to brain injury, despite recent neuropathological evidence to the contrary **(Ackermans *et al*. 2022; Ackermans 2025; Oyadeyi *et al*. 2026)**. This shift in emphasis from cranial sutures to horns and horn sheaths has left the contribution of the broader cranial architecture to impact mechanics comparatively understudied.

Despite strong evidence that cranial sutures modulate strain during impact, their contribution to whole-skull load transmission during headbutting remains poorly resolved. In the present study, we test how cranial sutures influence whole-skull mechanics during headbutting in domestic goats (*Capra hircus*) using biologically inspired finite element analysis (FEA), a technique that estimates stress and strain within a structure under specified loading conditions **(Rayfield 2007)**. Both sutural material properties **(Jaslow 1990)** and strain behaviour under impact loading **(Jaslow and Biewener 1995)** have already been measured experimentally in goats, allowing direct comparison between FE results and in vitro data. We hypothesise that models incorporating cranial sutures will exhibit substantially different strain magnitudes and distributions under simulated headbutting loads than models in which sutures are omitted. As suture patency changes through ontogeny, we further hypothesise that progressive fusion reduces the suture’s capacity to modulate and redistribute strain across the skull, with partially fused models expected to exhibit strain magnitudes and distributions intermediate between those of patent and fully fused conditions.

## Materials and Methods

### Model creation

An adult domestic goat (*Capra hircus*), with a skull length of 23 cm and an isotropic voxel size of 0.121 mm, was used to generate three-dimensional models from high-resolution micro-computed tomography (*μ*CT) data obtained from the MorphoSource repository (ummz:mammals:163707) **(Boyer *et al*. 2016)**. The specimen has relatively short horn cores, and keratinous horn sheaths were not present in the dataset. The microCT dataset was visualised in Avizo 3D 2024 (Thermofisher Scientific), with initial bone segmentation performed using the automatic hard tissue segmentation package BounTI **(Didziokas *et al*. 2024)**, followed by manual refinement. Small cavities, such as isolated voxels and islands within the segmented bones were filled using the ‘Dilation’ and ‘Erosion’ modules to facilitate the generation of a continuous, stable mesh, while larger anatomical cavities, including the frontal sinuses and braincase, were retained. Nasal turbinates were omitted from the models because their fine morphology and lower imaging resolution relative to the surrounding cranial bones hindered accurate mesh generation. Teeth were not segmented separately because they were not directly involved in the applied headbutting loads, and were instead assigned the same material properties as cranial bone across all models. This simplification has also been shown to have limited effects on comparative cranial stress and strain distributions **(Herbst *et al*. 2021)**. Cranial sutures were subsequently extracted using the ‘label interfaces’ module in Avizo. As many of the extracted sutures were too thin to mesh reliably, the entire skull was subjected to morphological dilation by one pixel prior to surface generation. This modest, uniform expansion provided sufficient thickness for the sutural interfaces to be meshed reliably in the three subsequent finite element models. A similar approach was previously applied in biomechanical studies of cranial sutures **(Curtis*, et al.* 2013; Jones*, et al.* 2017)**.

To investigate both the effects of suture presence and progressive suture fusion, three types of models were generated: a model with patent sutures (SUT), a model with partially fused sutures (PAR), and a fully fused model (FUS), in which sutures were given the same material properties as the surrounding bones. The FUS model therefore provided a no-suture comparison for testing how suture omission affects strain magnitude and distribution, while also representing the fully fused condition for assessing changes associated with reduced suture patency. To simulate partial fusion in the PAR models, cranial sutures were divided into anterior and posterior groups, with increased stiffness assigned to the posterior group while the anterior group remained patent. The posterior group comprised sutures associated with the frontal, parietal and occipital regions, including the continuous midline sutural interface extending anteriorly through the frontal and nasal bones, whereas the anterior group comprised the remaining sutures of the facial skeleton, primarily those associated with the maxilla, lacrimal, zygomatic and adjacent facial bones. This partition was informed by comparative observations of goat skulls, in which sutures associated with the frontal, parietal and occipital regions were largely fused or indistinct while facial sutures remained clearly visible.

### Finite Element Modelling

Surface models were imported into HyperMesh 2022.3 (Altair Engineering) and converted into solid 3D meshes composed of tetrahedral 10 node higher order elements (ABAQUS C3D10). Second-order elements were selected over four-node first-order (ABAQUS C3D4) elements because their quadratic displacement interpolation provides improved representation of bending and local strain gradients, while requiring fewer elements across the thickness of cranial sutures to achieve comparable numerical accuracy. The final mesh comprised 4 336 882 bone elements, 62 379 anterior suture elements, and 102 069 posterior suture elements. Mesh convergence tests were conducted to assess the influence of surface element size on the results **(McCurry *et al*. 2015)**. An element size of 1.2 mm was chosen for bone, and 0.9 mm for sutures (Table S1). Bone was modelled as a linear elastic, isotropic material with a Young’s modulus (E_bone_) of 15 055 MPa **(Adams *et al*. 2025)**. As suture material properties are currently unknown for goats, patent sutures were assigned a Young’s modulus of 50 MPa and a Poisson’s ratio of 0.3, following Jasinoski et al. (2010) **(Jasinoski *et al*. 2010)**, which averaged reported mammalian sutural properties from multiple sources. The same mesh was retained across all model states, with differences in suture patency represented through material property assignment. In the SUT models, both the anterior and posterior sutural regions were assigned patent suture elastic properties (E_ant_ = E_post_ = 50 MPa). In the PAR model, the anterior sutures remained patent (E_ant_ = 50 MPa), whereas the posterior sutures were assigned an intermediate stiffness (E_post_ = 1500 MPa) to approximate partial fusion in the absence of experimentally determined material properties for partially fused sutures in goats. In the FUS models, both sutural regions were assigned bone-equivalent properties (E_bone_ = 15 055 MPa), such that the sutures were no longer mechanically distinct from the surrounding bone, while remaining as separate components with independent section assignments to facilitate direct comparison during post-processing. FE models were restrained in all six degrees of freedom at the occipital condyles using thirty-six nodes on the right side, and only in the anteroposterior axis on the left side (Figure 2). This simulates the reaction between the skull and cervical vertebrae during a headbutt, while also preventing overconstraint of the models at the relatively flexible craniovertebral junction (CVJ). A total force of 3000 N was applied to the models to represent peak impact loading. This value was scaled from values used in earlier studies **(Jaslow and Biewener 1995; Farke 2008)**, and is within the previously reported estimates for goats to 6000 N) **(Kitchener 1985)**, accounting for differences in skull size. Three loading scenarios (bilateral, unilateral, and frontal) were applied to each of the three model types, resulting in nine finite element simulations. These loading scenarios were selected to represent contrasting impact configurations and to test whether the mechanical influence of cranial sutures changes with loading direction and symmetry. Bilateral loading represented a symmetrical impact distributed between the two horn cores, with the force divided equally between the left and right sides and applied to thirty nodes at each horn-core base. Unilateral loading represented an asymmetric impact concentrated on one side of the skull, with the full load applied to thirty nodes at the left horn-core base. Frontal loading represented a midline impact applied to the ectocranial surface of the paired frontal bones immediately anterior to the horn cores, with the load distributed across fifteen nodes on either side of the interfrontal suture, representing impacts directed between the horns onto the forehead of an opponent as described during natural headbutting behaviour **(Geist 1971)** To approximate physiological loading, forces were oriented so that their combined vector passed approximately through the center of the foramen magnum **(Farke 2008)** (Figure 2). All simulations were conducted as static analyses and therefore represent the mechanical response of the skull at peak applied load rather than the time-dependent dynamics of an impact event. A static approach was used to isolate the effects of suture condition and loading configuration while avoiding assumptions regarding impact duration, acceleration, damping and strain-rate-dependent material behaviour, for which sufficiently constrained species-specific data are currently unavailable. Models were imported into and solved using Abaqus 6.14 (Dassault Systèmes Simulia).

**Figure 2.**
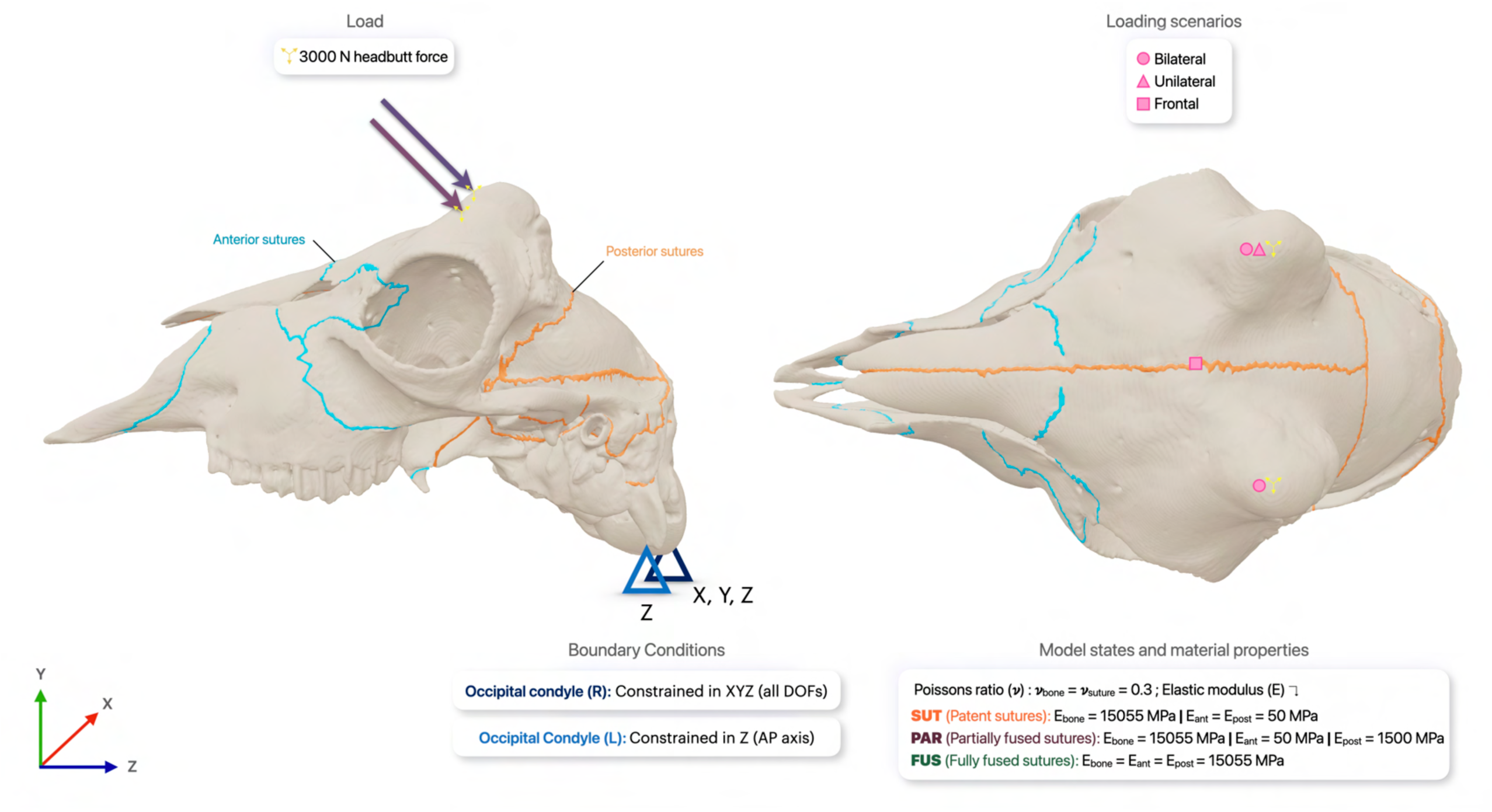
Segmented skull of *Capra hircus* showing cranial sutures in (a) lateral and (b) dorsal views, and finite element model setup used in this study.

Biomechanical performance was evaluated by comparing the contour plots of compressive or minimum principal strains (ε*_Min_*), tensile or maximum principal strains (ε*_Max_*), and elastic strain energy density (ESEDEN), representing the elastic energy stored per unit volume of material. To visualize internal strain distributions and energy storage, FE models were sectioned along the midsagittal plane using the XY-cut tool in Abaqus, exposing the medial surfaces of the skull. Element-level field outputs and coordinates were exported from Abaqus as report (.rpt) files, separated by cranial bone, anterior suture, and posterior suture regions, and subsequently processed in Python (version 3.12.11) for quantitative analysis. Equivalent von Mises strain (*ε_vM_*) was used as a scalar measure of the overall strain state, integrating the three principal strains and providing a useful indicator of bone mechanical performance **(Curtis *et al*. 2011)**. *ε_vM_* was calculated from the three principal strains as

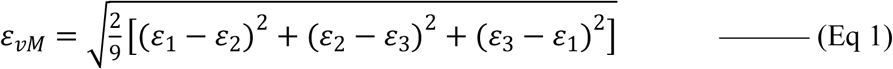

where *ε*_1_, *ε*_2_, and *ε*_3_ represent the maximum, intermediate, and minimum principal strains, respectively. To minimise the influence of highly localised numerical peaks associated with load application and constraint regions, quantitative spatial comparisons were based on the 95th percentile (P95) rather than maximum values **(Walmsley *et al*. 2013)**. Spatial variation in εvM and ESEDEN was quantified along the anteroposterior (AP) and mediolateral (ML) axes by grouping elements according to their spatial coordinates. Along the AP axis, bone elements were normalised to the full skull length, whereas anterior and posterior suture elements were normalised separately to the portion of the skull length occupied by each group and displayed consecutively. Along the ML axis, element positions were normalised across the skull width, with the midsagittal plane as the midpoint, allowing comparisons between the working and balancing sides under unilateral loading. For both axes, elements were grouped into 2% intervals, and the 95th percentile (P95) of εvM and ESEDEN was calculated within each interval.

## Results

Across all loading regimes, the inclusion of cranial sutures altered both the magnitude and spatial distribution of strain within the skull as compared to models without sutures (Table S2, Figure 3, electronic supplementary material, Figure S1-S2). In models with fully fused sutures (FUS), strain was highly localised, with largely compressive regions concentrated around the base of the horn core and dorsal regions of the adjacent frontal bones, while tensile hotspots occurred as discrete patches surrounding the horn core bases and across the frontal bones. In contrast, models with patent sutures (SUT) showed more extensive compressive and tensile strains associated with the cranial suture network, extending across the frontal and parietal regions and into the anterior regions like the nasals and incisive bones. Models with partially fused sutures (PAR) generally showed an intermediate pattern, with strain concentrated around the posterior sutural regions and adjacent bones. Elastic strain energy density (ESEDEN) showed similar patterns of distribution, with elevated values that were more restricted to the neurocranium in FUS models, but extended across sutural and adjacent cranial regions in SUT and PAR models (Figure 4). Across loading regimes, SUT models showed the clearest spatial differentiation, with elevated strain and strain energy density extending across multiple sutural regions and the midsagittal plane, whereas these distributions became progressively more restricted as sutural stiffness increased. These differences were particularly pronounced under unilateral loading, which produced the greatest asymmetry between the working and balancing sides (Figure 5).

**Figure 3.**
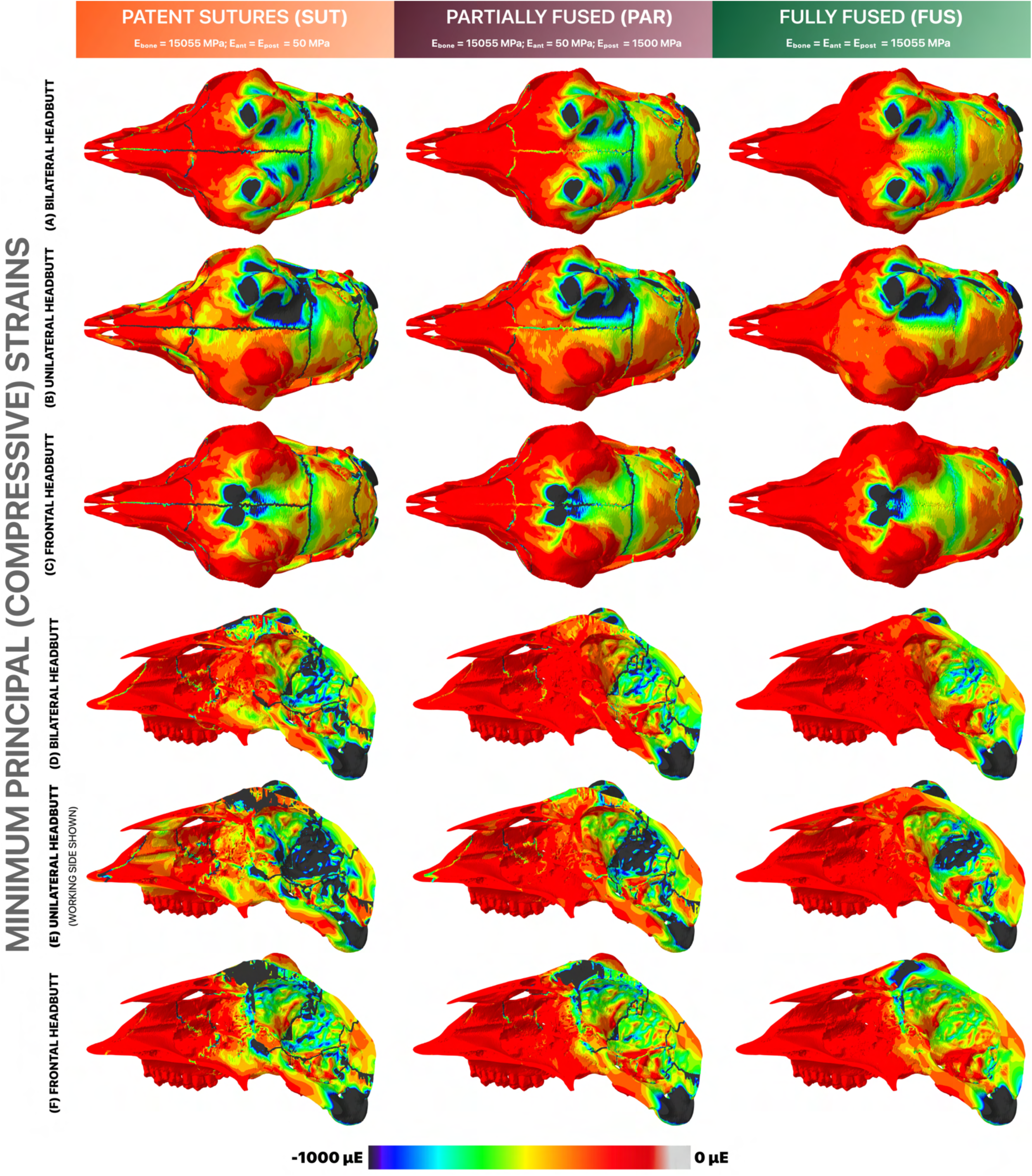
Minimum principal (compressive) strain in patent-suture (SUT), partially fused (PAR) and fully fused (FUS) models under (A,D) bilateral, (B,E) unilateral and (C,F) frontal loading in (A-C) dorsal and (D-F) internal views. Cooler colours indicate higher compressive strain, warmer colours indicate strains closer to zero, and black denotes strains ≤ −1000 µε.

**Figure 4.**
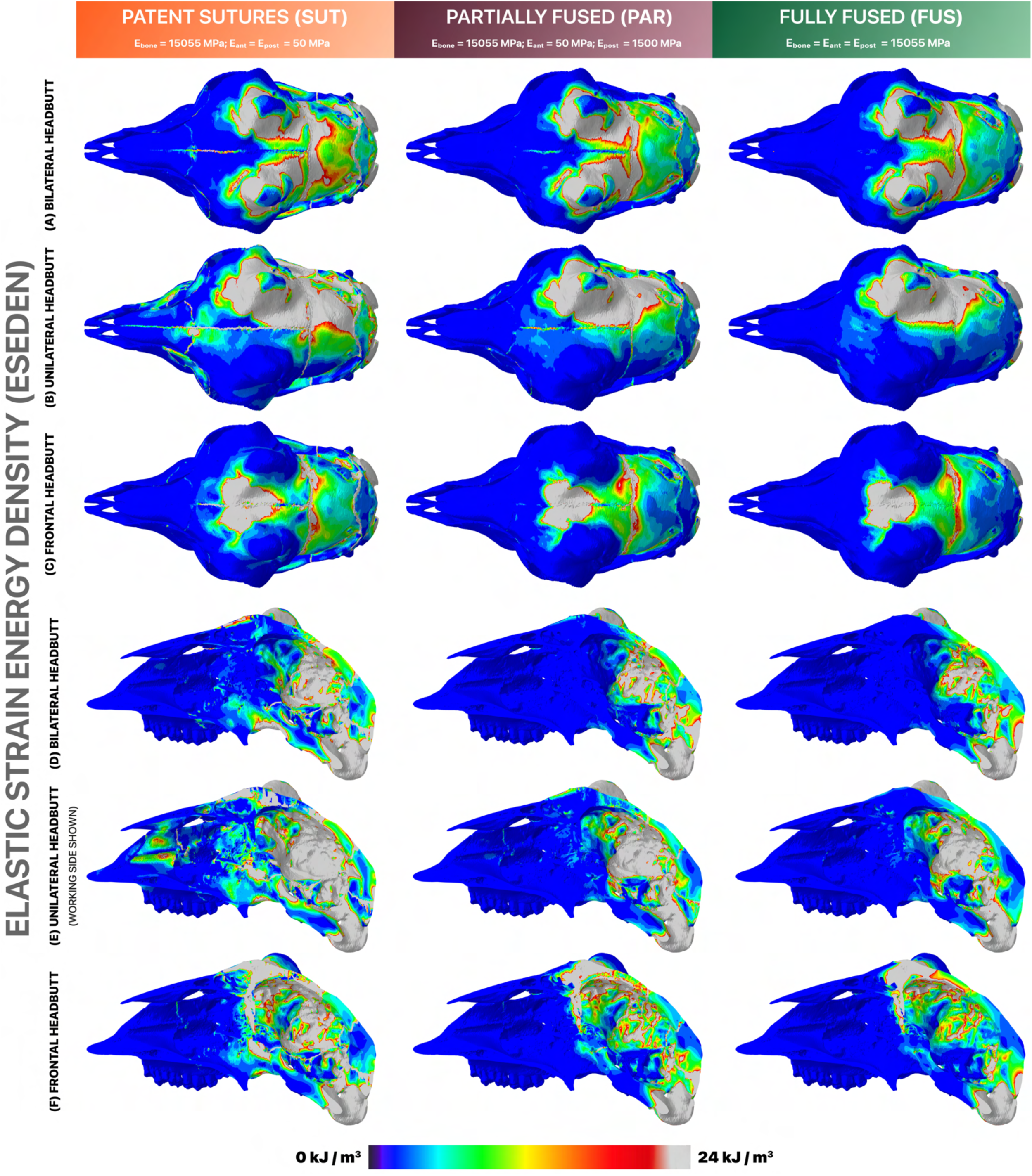
Elastic strain energy density in patent-suture (SUT), partially fused (PAR) and fully fused (FUS) models under (A,D) bilateral, (B,E) unilateral and (C,F) frontal loading in (A-C) dorsal and (D-F) internal views. Cooler colours indicate lower energy density, warmer colours indicate higher energy density, and grey denotes values >24 kJ m⁻³.

**Figure 5.**
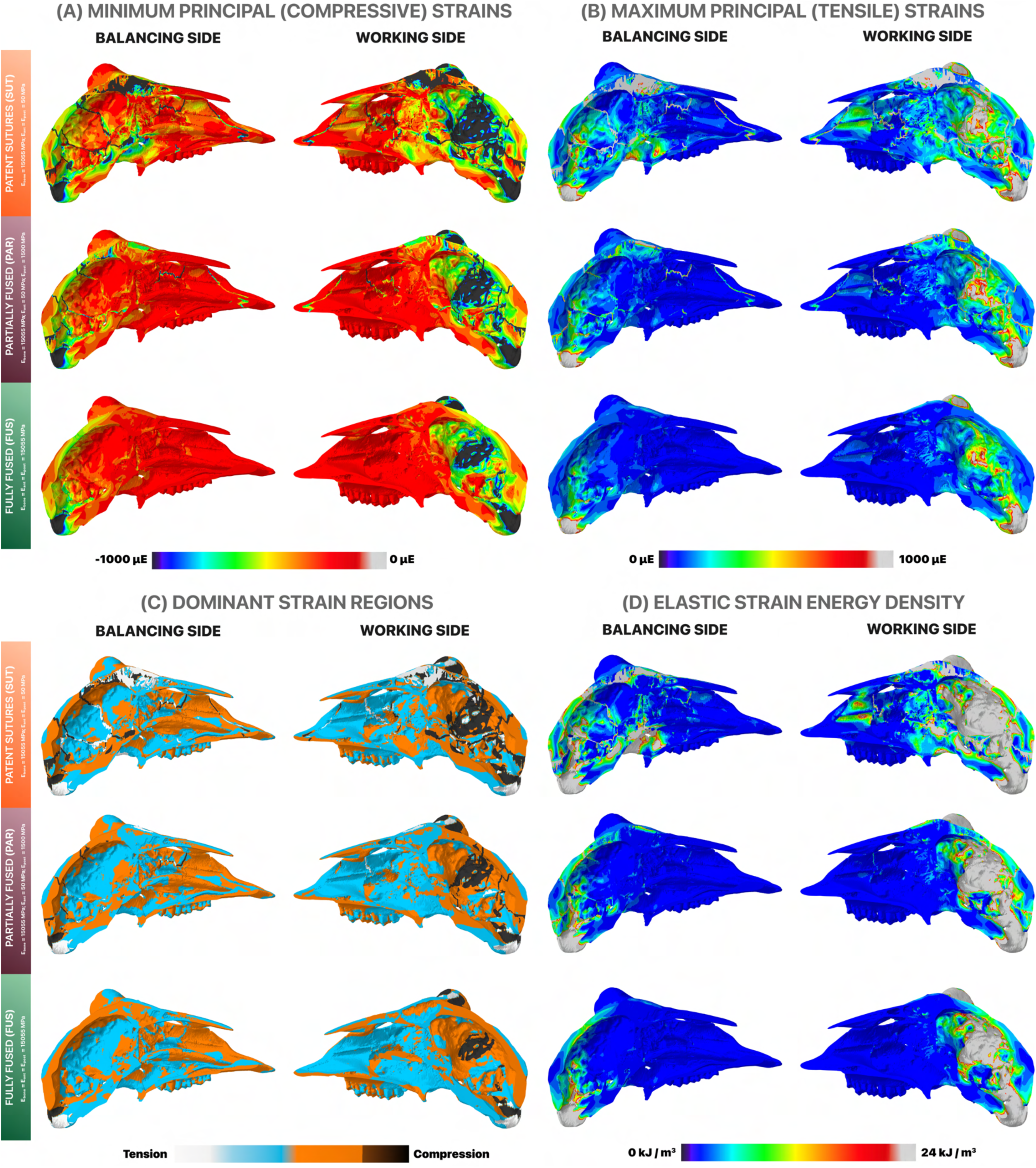
(A) Minimum principal (compressive) strain, (B) maximum principal (tensile) strain, (C) dominant strain state (tensile versus compressive), and (D) elastic strain energy density in patent-suture (SUT), partially fused (PAR), and fully fused (FUS) models under unilateral headbutting loading, shown in working- and balancing-side views.

Cumulative equivalent von Mises strain distributions showed a corresponding increase in the proportion of the skull experiencing elevated strain. At approximately 500 µε, around 20% of total skull volume exceeded this strain in SUT models, compared with approximately 15% in PAR models and 10% in FUS models (Figure 6a). Differences were substantially greater when the suture elements were isolated, with approximately 80–90% of suture volume exceeding 500 µε in SUT models, compared with approximately 50–60% in PAR models and less than 10% in FUS models (Figure 6b). Although suture elements comprised only 8.47% of total skull volume, they contained 22–43% of total strain energy in SUT models, compared to 3–7% in PAR models and 1–3% in FUS models (Table S3). Energy density in suture elements of SUT models was 8–12 times greater than in PAR models and 19–31 times greater than in FUS models (electronic supplementary material, Figure S3-S4).

**Figure 6.**
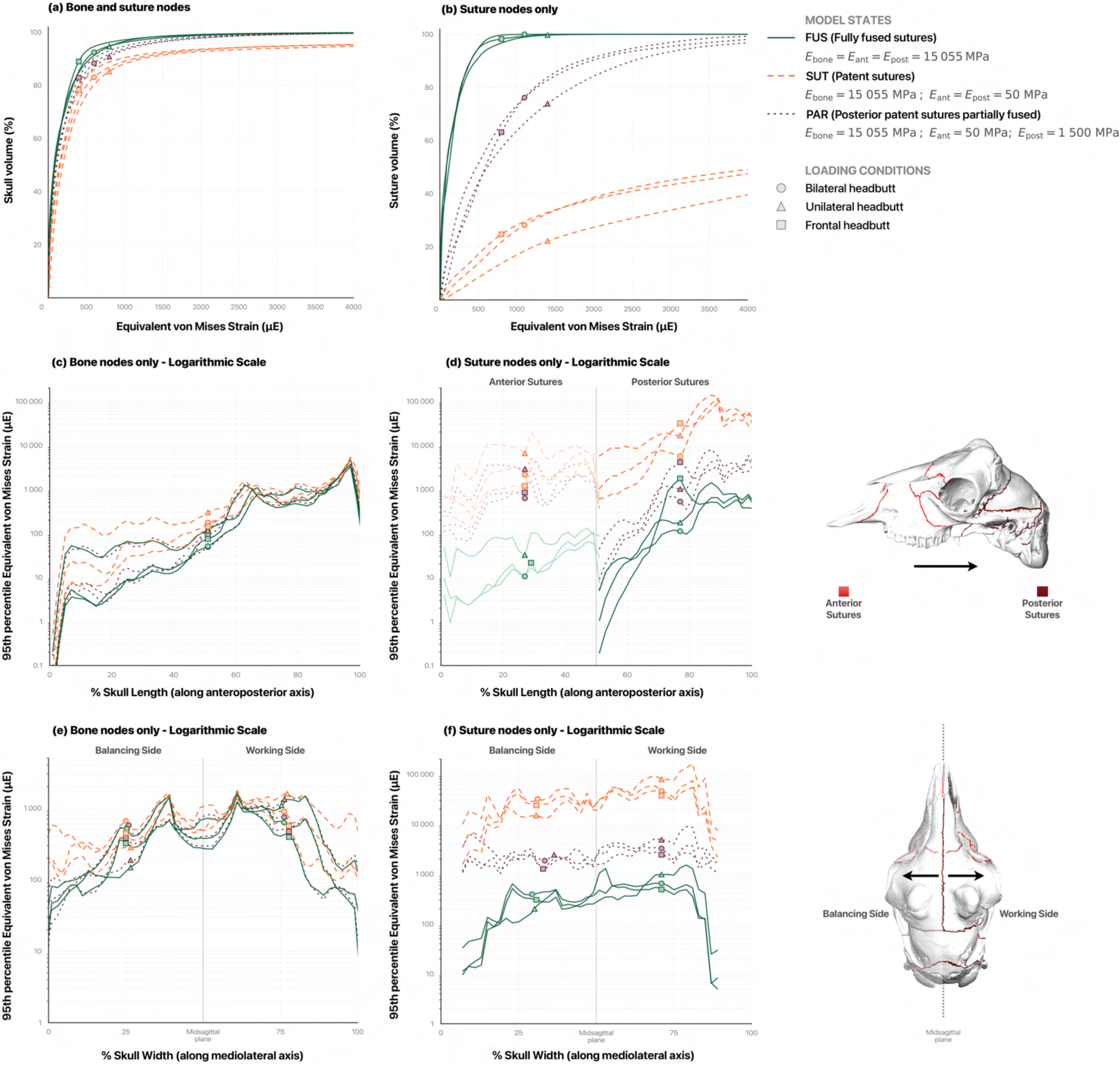
Equivalent von Mises (*ε_vM_*) strain distributions among patent-suture (SUT), partially fused (PAR) and fully fused (FUS) models. Cumulative *ε_vM_* strain distribution for (A) bone and suture elements, and (B) suture elements only, expressed as percentage of volume. 95th percentile *ε_vM_* logarithmic strain along the anteroposterior axis for (C) bone and (D) sutures, and mediolateral axis for (E) bone and (F) sutures.

Along the anteroposterior axis, strain in bone elements remained broadly similar among models, whereas strain in suture elements diverged markedly in the posterior region. Peak P95 equivalent von Mises strain in posterior suture elements reached approximately 90 000–137 000 µε in SUT models, more than an order of magnitude greater than PAR and FUS models across much of the posterior suture region, whereas peak strain in bone elements remained below approximately 5 400 µε (Figure 6c,d). Energy density showed the same posterior concentration, with peak binned values in posterior suture elements in SUT models reaching 328–821 kJ m⁻³ across loading regimes (electronic supplementary material, Figure S3-S4).

Differences among model states were particularly apparent during unilateral headbutts, with whole-skull P95 *ε_vM_* reaching 1562 µε in SUT models, compared with 918 µε in PAR, and 718 µε in FUS models (Table S2). In FUS models, elevated levels of compressive strain and elastic energy density were concentrated around the working-side horn core base and adjacent frontal bone, with comparatively limited extension away from the neurocranial bones. In SUT models, elevated strain and energy density extended along the interfrontal and frontoparietal sutures towards the balancing-side horn core and anteroventrally through the frontal and nasal regions, while PAR models showed similar but reduced patterns. Although strain magnitudes remained greatest on the working side in all models, SUT showed substantially greater transmission of strain towards the balancing side and anterior skull than either PAR or FUS models (Figure 5). Compressive strains was concentrated predominantly around the working-side horn-bearing frontal bone region, whereas larger regions of the balancing side were dominated by tensile strains (electronic supplementary material, Figure S2). Along the mediolateral axis, strain in bone elements remained comparatively similar among models, but SUT models maintained elevated strain across the midsagittal plane and into the balancing side, whereas PAR and FUS showed a relative decline in strain around the midsagittal region (Figure 6e). Strain in bone elements on the balancing side was approximately 45–53% greater in SUT than in PAR and FUS, with energy density approximately twofold greater (electronic supplementary material, Figure S4e). When suture elements were isolated, these differences were considerably greater for both strain and energy density (Figure 6f; electronic supplementary material, Figure S4f). Strain in suture elements in SUT models reached 76 000 µε on the working side and remained around 18 000 µε on the balancing side, whereas balancing-side strain in suture elements remained below 2 400 µε in PAR and 250 µε in FUS (Figure 6f). Similar trends were observed for energy density, with substantially greater values on the balancing side in SUT than in PAR or FUS. This difference was again greatest during unilateral head impacts, where energy density in suture elements reached 233 kJ m⁻³ on the working side and 14 kJ m⁻³ on the balancing side in SUT models, compared with 1.5 kJ m⁻³ on the balancing side in PAR and 0.5 kJ m⁻³ in FUS. Across loading regimes, suture elements in SUT contained 22–43% of total skull strain energy, reaching median values of 47–121 kJ m⁻³.

## Discussion

Increasing suture stiffness reduces the capacity of the sutural network to redistribute strain across the skull. The results from finite element analysis (FEA) support both of our hypotheses, demonstrating that models with patent sutures (SUT) and fully fused sutures (FUS) differed substantially in strain magnitude and regional distribution, particularly within the internal cranial structures, while partially fused suture (PAR) models generally exhibited intermediate patterns. Overall, under static loading conditions representative of headbutting, patent sutures increased strain magnitudes while promoting a wider distribution of strain and elastic strain energy throughout the cranial vault and facial skeleton, rather than solely reducing strain within the neurocranium.

Our findings are consistent with experimental work on goats by Jaslow and Biewener (1995) **(Jaslow and Biewener 1995)**, with strain in patent suture elements exceeding that of bone elements by more than an order of magnitude across much of the suture network and greatly exceeding values in the partially and fully fused models. The regional distribution of principal strains was also broadly consistent with their experimental observations, with compression predominating in the frontal and parietal regions during bilateral loading and greater asymmetry between the working and balancing sides under unilateral loading. Although the increase in strain associated with patent sutures may seem counterintuitive, higher strain within compliant sutures promotes a broader distribution of deformation across the skull, potentially reducing regions of very low strain and limiting highly localised strain concentrations, which in turn may influence bone modelling and remodelling **(Frost 1994, 2003; Curtis*, et al.* 2013)**. Such an effect could be particularly important in headbutting bovids, where the skull is repeatedly exposed to impact loading throughout life.

Most previous experimental and finite element studies of cranial sutures have focused on feeding biomechanics, with studies in lizards and pigs demonstrating that patent sutures act as compliant interfaces that deform under load and contribute to strain distribution across the skull during biting **(Moazen*, et al.* 2008; Bright and Groning 2011; Curtis*, et al.* 2013; Jones*, et al.* 2017)**. While Wang et al. (2010) **(Wang *et al*. 2010)** and Sharp et al. (2023) **(Sharp *et al*. 2023)** reported broadly similar effects in macaque and rat skulls, respectively, under static feeding loads, with sutures increasing deformation or altering local strain magnitudes, both found relatively little effect on broader strain patterns away from the suture sites. In contrast, our headbutting simulations reveal more extensive regional and internal differences in strain distribution, suggesting that the mechanical influence of cranial sutures may depend strongly on loading regime, cranial architecture and suture volume fraction. Patent sutures therefore function not only as local compliant joints, but as an integrated cranial network that influences regional deformation and load transmission.

Mechanical tests on goat cranial bone further show that sutured regions absorb substantially more impact energy per unit volume than adjacent bone, and that this energy-absorbing capacity increases with greater sutural interdigitation **(Jaslow 1990)**. Similarly in our models suture elements comprised only 8.47% of total skull volume, but contained 22–43% of total strain energy in the patent-suture condition, demonstrating their disproportionate contribution to elastic energy storage This increased energy absorption reflects the collagen-rich nature of sutures, as collagen can dissipate much more energy than mineralised bone and, in more interdigitated sutures, occurs in greater volume owing to the enlarged joint surface area **(Wainwright *et al*. 1976; Jaslow 1990)**.

Theoretical models of bone–suture complexes further indicate that suture morphology and material properties strongly influence dynamic behaviour, with more hierarchically interlocked, compliant and fibre-aligned sutures enhancing stress attenuation, energy absorption and the homogenisation of stresses in adjacent bones **(Jasinoski*, et al.* 2010; Zhang and Yang 2015)**. Rather than simply attenuating stress, sutures facilitate the redistribution of strain and strain energy across cranial elements, while simultaneously accommodating growth, mastication, and other routine cranial deformations, thereby modulating both the magnitude and spatial pattern of strain **(Rafferty and Herring 1999; Moazen*, et al.* 2008)**.

The heterogeneous strain patterns observed along sutural lengths in our headbutting models align with the concept of regional functional specialisation described by Herring and colleagues. In the porcine zygomatico-squamosal suture, different segments experienced contrasting loading during mastication **(Herring and Mucci 1991)**. Similar regional differences have been reported across craniofacial sutures in pigs, including tensile loading of the interfrontal suture and compressive loading of the internasal and nasofrontal sutures **(Rafferty and Herring 1999)**. More broadly, Herring (2008) **(Herring 2008)** argued that sutural morphology and mechanical properties reflect the predominant local loading environment, with tensile and compressive loading producing different structural and cellular responses. Similarly, different portions of the cranial suture network in our models were dominated by tension or compression, rather than experiencing a uniform strain regime, and these patterns varied across the skull, and between the working and balancing sides during unilateral loading (Figure 5; electronic supplementary material, Figure S2). Patent sutures showed the clearest spatial differentiation, with elevated strain and strain energy density distributed across multiple sutural regions and the midsagittal plane, whereas these patterns became progressively more restricted as sutural stiffness increased. Local variation in sutural morphology may allow different segments of the same suture to accommodate contrasting or shifting gradients of tension and compression. This provides a plausible morphological basis for the sutures’ hinge-like behaviour proposed by Jaslow and Biewener (1995) **(Jaslow and Biewener 1995)**, in which deformation and bending at sutural interfaces contribute to energy absorption during impact. Highly interdigitated regions may therefore be better suited to resisting compression, while simpler regions may accommodate tension, allowing different portions of the suture network to deform in response to the local loading environment **(Herring and Mucci 1991)**.

Herring and Teng (2000) **(Herring and Teng 2000)** showed that in pigs, patent sutures around the braincase permit differential bending across the cranial wall, with the ectocranial surface predominantly under tension and the endocranial surface under compression. A comparable pattern was evident across most of our simulations. Notably, this pattern was absent during unilateral loading in the FUS model, where both surfaces were predominantly compressive, suggesting that fusion of the sutural network can alter the mode of cranial deformation under asymmetric loading.

The broader distribution of strain seen in models with patent sutures has important implications for understanding how headbutting bovids accommodate repeated high-energy impacts. Although the horn cores and frontal bones receive much of the initial impact load, repeated concentrations of strain within these regions could increase the risk of localised skeletal failure. Patent sutures instead extend deformation through the cranial vault and facial skeleton, rather than largely restricting it to the frontal and neurocranial regions, thereby engaging a greater proportion of the skull in load transmission, while partially fused sutures retain this effect to a lesser degree. Our results suggest that the mechanical response to headbutting-related loads depends on the behaviour of the cranium as an integrated structure, rather than on the horn cores or frontal bones alone as suggested in previous studies. Farke (2008) **(Farke 2008)** similarly found that frontal sinuses alone did not consistently reduce endocranial strain magnitudes and provided only limited impact mitigation, instead implicating horn sheaths and cranial sutures as important components of cranial load management.

Headbutting occurs across sexes and age classes in bovids, with freely interacting domestic goats engaging in hundreds of head impacts per week **(Oyadeyi*, et al.* 2026)**, while in wild headbutting bovids such as bighorn sheep and muskoxen, repeated clashes are concentrated during the annual rut and individual fights can comprise 4–20 impacts **(Ackermans*, et al.* 2022)**. In this context, patent sutures may help limit localised skeletal damage by distributing deformation across a greater proportion of the skull, while still accommodating substantial strain within the neurocranium. Recent neuropathological evidence documenting lesions consistent with TBI in headbutting bovids suggests that repeated impacts can result in cumulative brain damage despite substantial cranial specialisations **(Ackermans*, et al.* 2022; Oyadeyi*, et al.* 2026)**. Such pathology does not necessarily imply that these adaptations are ineffective; rather, they may mitigate the immediate mechanical consequences of head impacts sufficiently to permit survival and reproductive behaviour, while still allowing neurological damage to accumulate over time **(Ackermans 2023)**. Preliminary analysis of skull–brain motion in goats suggest relatively strong coupling between the brain and skull, with a lack of the coup–contrecoup effect observed in humans **(Srinivas *et al*. in prep)**.

Ontogenetic changes in suture patency add further complexity to cranial biomechanics. Although increasing suture complexity and interdigitation during ontogeny can enhance stiffness and energy absorption **(Jaslow 1990; Margulies and Thibault 2000; White *et al*. 2025)**, progressive fusion replaces the compliant sutural interface with bone, diminishing their capacity to function as compliant, load-sharing joints. In goats, progressive fusion has been documented within the parietal region, beginning with the interparietal suture and subsequently extending along the sagittal suture **(Yi *et al*. 1998)**. Our results suggest that this transition reduces deformation and elastic energy storage within the suture network, restricting strain and strain energy distributions more strongly to the frontal and neurocranial regions, with potential implications for susceptibility to brain injury (Figures 3-4). The relationship between cranial strain and brain-tissue injury remains to be tested directly. The persistence of patent or partially patent sutures into adulthood may therefore reflect a balance between increasing cranial stiffness and retaining sufficient sutural compliance to redistribute impact loads. As bovids exhibit considerable diversity in horn form and facial proportions but relatively conservative skull and braincase shape **(Ackermans and Reidenberg 2026)**, largely constrained by allometry and diet **(Bibi and Tyler 2022)**, variation in suture morphology and fusion may provide an additional means of modifying cranial mechanical performance without requiring major changes in overall skull form.

Our findings also have important methodological implications for other studies of high impact mechanics. Biomechanical studies of bovids and headbutting often simplify or omit cranial sutures, focusing on horns, horn cores, and keratinous sheaths, effectively treating the skull as a fused shell. Such simplifications can substantially alter estimates of strain magnitude, distribution and load transmission, potentially affecting the interpretation of fracture risk, neurocranial loading or injury thresholds **(Adriaens 2019)**. Future studies of headbutting, horn performance and impact mitigation should therefore account for sutural compliance when modelling whole-skull mechanics. The simulations in this study represent peak loading under static conditions and therefore do not capture inertial, strain-rate-dependent or time-dependent responses during impact. Although dynamic analyses are computationally feasible, their biological validity depends on accurately constraining loading conditions and time-dependent material properties, for which species-specific experimental data remain limited. Recent experimental validation of the dynamic response of a muskox cranial FE model under controlled harmonic excitation demonstrates the potential of combining scanning laser Doppler vibrometry with dynamic simulations **(Foucher *et al*. 2026)**. Future work comparing static and dynamic simulations under both feeding and headbutting loads will help determine how dynamic loading modifies the mechanical role of cranial sutures.

The implications of the present study also extend beyond headbutting bovids. In helmeted hornbills, an unusually reinforced yet mobile craniofacial joint illustrates the potential importance of integrating compliant and rigid cranial regions in headbutting animals **(Schindler *et al*. 2026)**. Similarly, sutural morphology and material properties can influence local strain patterns and fracture propagation in the human skull **(Maloul *et al*. 2014)**. Our results therefore suggest that joints between skull bones can substantially modify how loads are transmitted through the cranium, and that their mechanical importance cannot be inferred from external skull shape alone. Understanding when and how sutures influence cranial deformation can inform comparative studies of feeding and impact behaviour, and the design of bioinspired structures intended to redistribute repeated impact loads.

## Conclusion

Overall, our results show that cranial sutures do not simply reduce strain during head impact, but redistribute deformation and strain energy across the skull. Their mechanical influence depends on suture patency and loading regime, with progressive fusion shifting deformation towards more localised regions of the frontal bones and neurocranium. Cranial sutures should therefore be considered an integral component of whole-skull mechanics during high-magnitude impact loading.

## AUTHOR CONTRIBUTIONS

AS and NLA designed the research. AS, CJM, and NLA collected the data. AS performed the analyses and wrote the manuscript. All authors discussed the results and contributed to manuscript revisions.

## ACKNOWLEDGMENTS

We thank Marius Didziokas for their help with BounTI software. We also thank Andrew Farke and Jen Bright for their comments and suggestions on the methodology and the manuscript.

