## Supplemental figures and tables for "Biomechanical function of cranial sutures in headbutting goats"


**Table S1.** Details of 3D meshes, including element and node count, and element sizes used for finite element analysis in this study.

| Property / Component | Elements | Nodes | Element Size (mm) | Element sizes for mesh convergence tests (mm) |
| --- | --- | --- | --- | --- |
| Cranium | 4,336,882 | 6,262,549 | 1.2 | 0.9 - 1.5 |
| Anterior Sutures | 62,379 | 123,301 | 0.9 | 0.6 -1 |
| Posterior Sutures | 102,069 | 200,660 | 0.9 | |
| **Total** | **4,501,330** | **6,586,510** | | |

**Table S2.** 95th percentile maximum principal strain (EMax), minimum principal strain (EMin), and equivalent von Mises strain (EvM) for patent-suture (SUT), fully fused (FUS), and partially fused (PAR) models under bilateral, unilateral, and frontal loading.

| **Loading** | **Model** | $P95\ \varepsilon_{\mathrm{Max}}\ (\mu\varepsilon)$ | $P95\ \varepsilon_{\mathrm{Min}}\ (\mu\varepsilon)$ | $P95\ \varepsilon_{\mathrm{vM}}\ (\mu\varepsilon)$ |
| --- | --- | --- | --- | --- |
| Bilateral | **SUT** | 991.41 | -1170.07 | 1319.45 |
| | **PAR** | 591.87 | -773.11 | 817.86 |
| | **FUS** | 434.41 | -604.51 | 618.00 |
| Unilateral | **SUT** | 1187.26 | -1433.33 | 1561.54 |
| | **PAR** | 640.82 | -915.10 | 918.03 |
| | **FUS** | 476.27 | -721.40 | 717.68 |
| Frontal | **SUT** | 848.93 | -1044.10 | 1144.13 |
| | **PAR** | 471.43 | -685.92 | 698.45 |
| | **FUS** | 339.25 | -522.79 | 511.27 |

**Table S3.** Strain energy and 95th percentile strain energy density (ESEDEN) for patent-suture (SUT), fully fused (FUS), and partially fused (PAR) models under bilateral, unilateral, and frontal loading. Suture elements comprised 8.47% of total skull volume in all models.

| **Loading** | **Model** | **Bone energy (mJ)** | **Suture energy (mJ)** | **Total energy (mJ)** | **Suture energy (% total)** | **Bone P95 ESEDEN (kJ $m^{-3}$)** | **Suture P95 ESEDEN (kJ $m^{-3}$)** |
| --- | --- | --- | --- | --- | --- | --- | --- |
| Bilateral | **SUT** | 470.93 | 173.97 | 644.90 | 26.98 | 7.93 | 75.62 |
| | **PAR** | 424.12 | 13.53 | 437.65 | 3.09 | 4.49 | 7.67 |
| | **FUS** | 418.28 | 3.98 | 422.26 | 0.94 | 3.63 | 2.48 |
| Unilateral | **SUT** | 343.03 | 258.32 | 601.36 | 42.96 | 9.92 | 121.40 |
| | **PAR** | 284.29 | 20.75 | 305.04 | 6.80 | 5.89 | 10.09 |
| | **FUS** | 273.48 | 7.07 | 280.55 | 2.52 | 5.08 | 4.58 |
| Frontal | **SUT** | 396.62 | 112.29 | 508.92 | 22.06 | 5.76 | 47.02 |
| | **PAR** | 357.22 | 10.98 | 368.20 | 2.98 | 3.01 | 6.23 |
| | **FUS** | 348.27 | 5.46 | 353.72 | 1.54 | 2.46 | 2.51 |

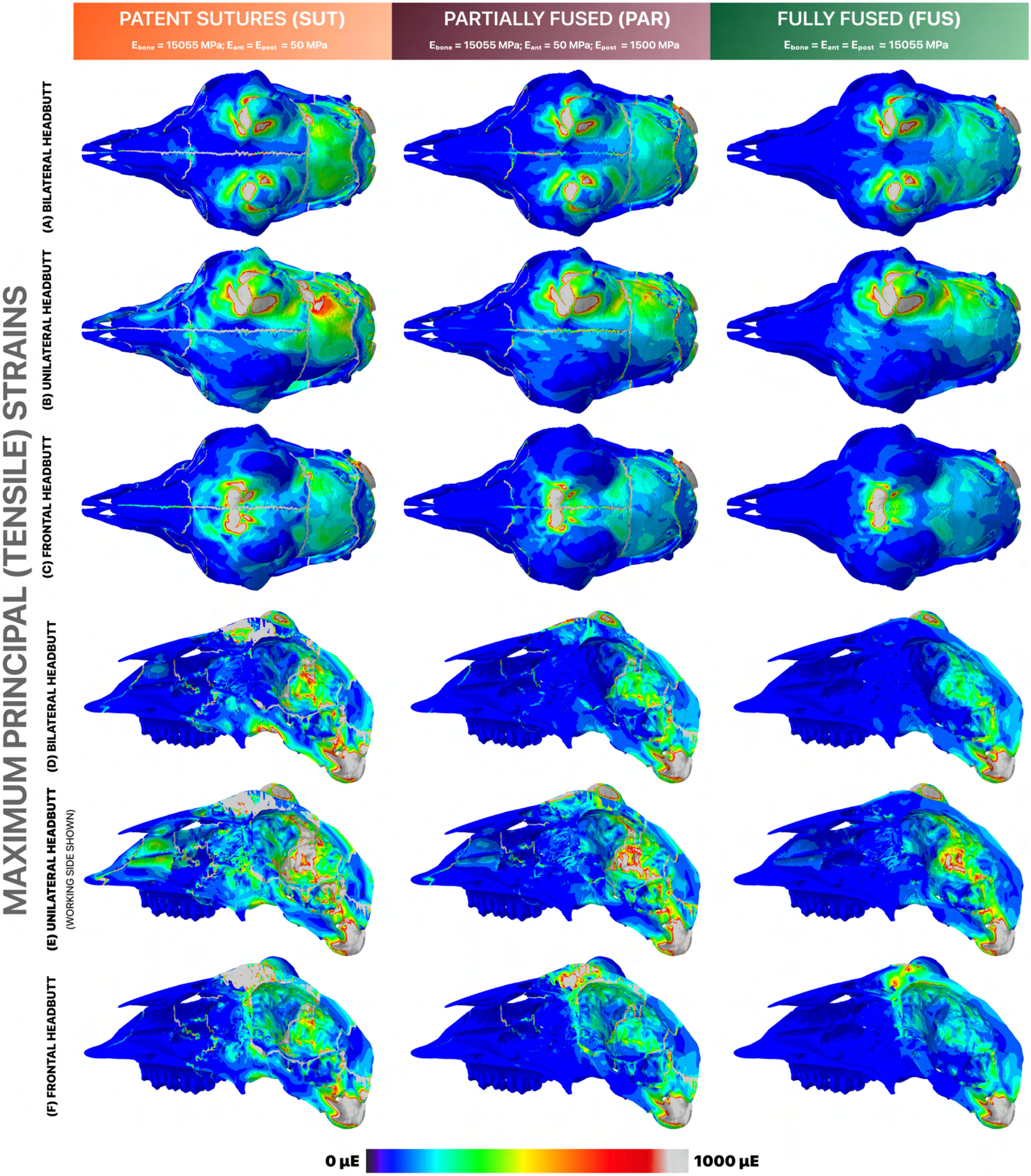


**Figure S1.** Maximum principal (tensile) strain in patent-suture (SUT), partially fused (PAR) and fully fused (FUS) models under (A,D) bilateral, (B,E) unilateral and (C,F) frontal loading in (A-C) dorsal and (D-F) internal views. Cooler colours indicate lower tensile strain, warmer colours indicate higher tensile strains, and black denotes strains greater than 1000 µε (in microstrain).

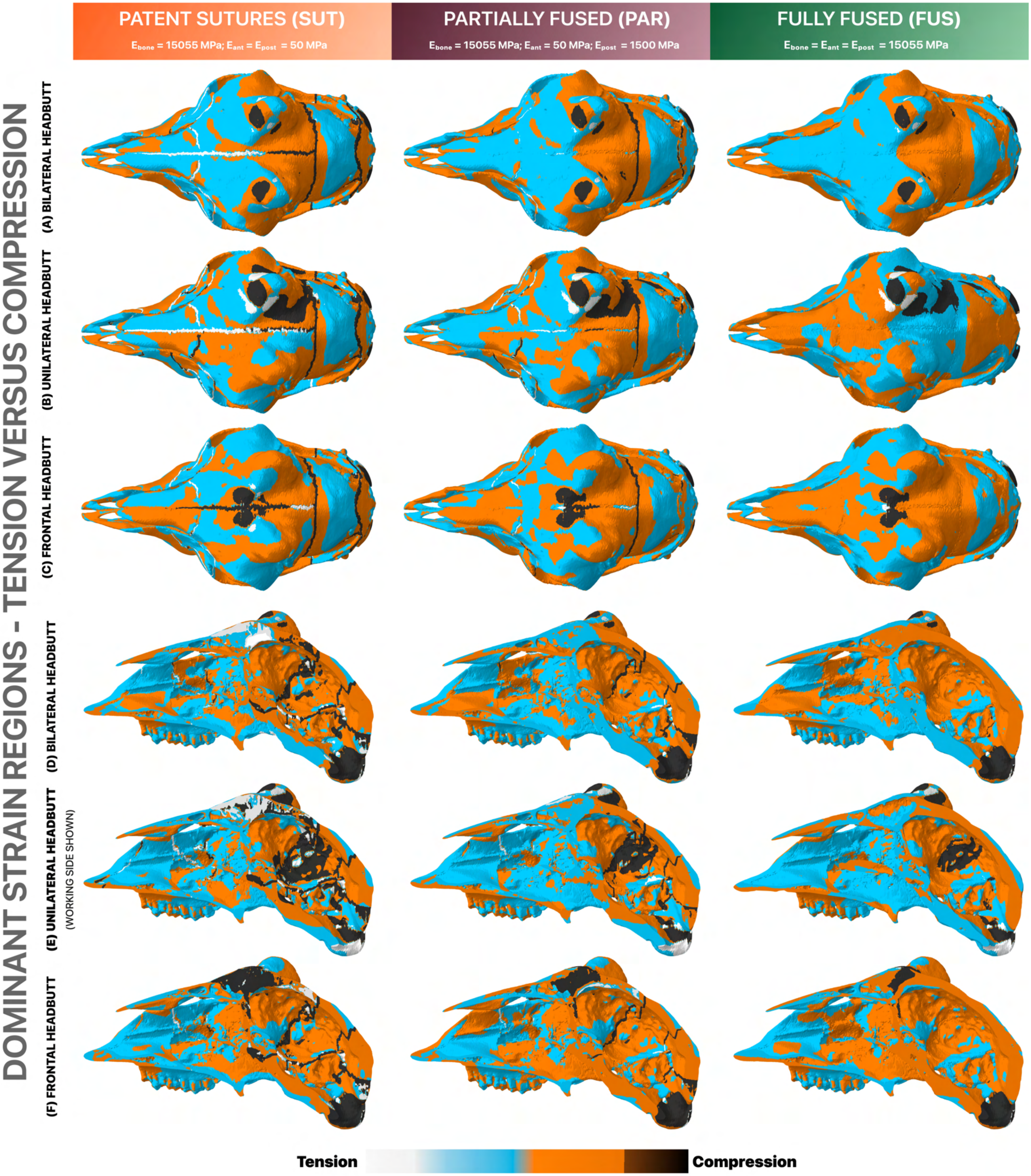


**Figure S2.** Plots of whether strains are dominated by tension (blue, white) or compression (orange, black) in patent-suture (SUT), partially fused (PAR) and fully fused (FUS) models under (A,D) bilateral, (B,E) unilateral and (C,F) frontal loading in (A-C) dorsal and (D-F) internal views.

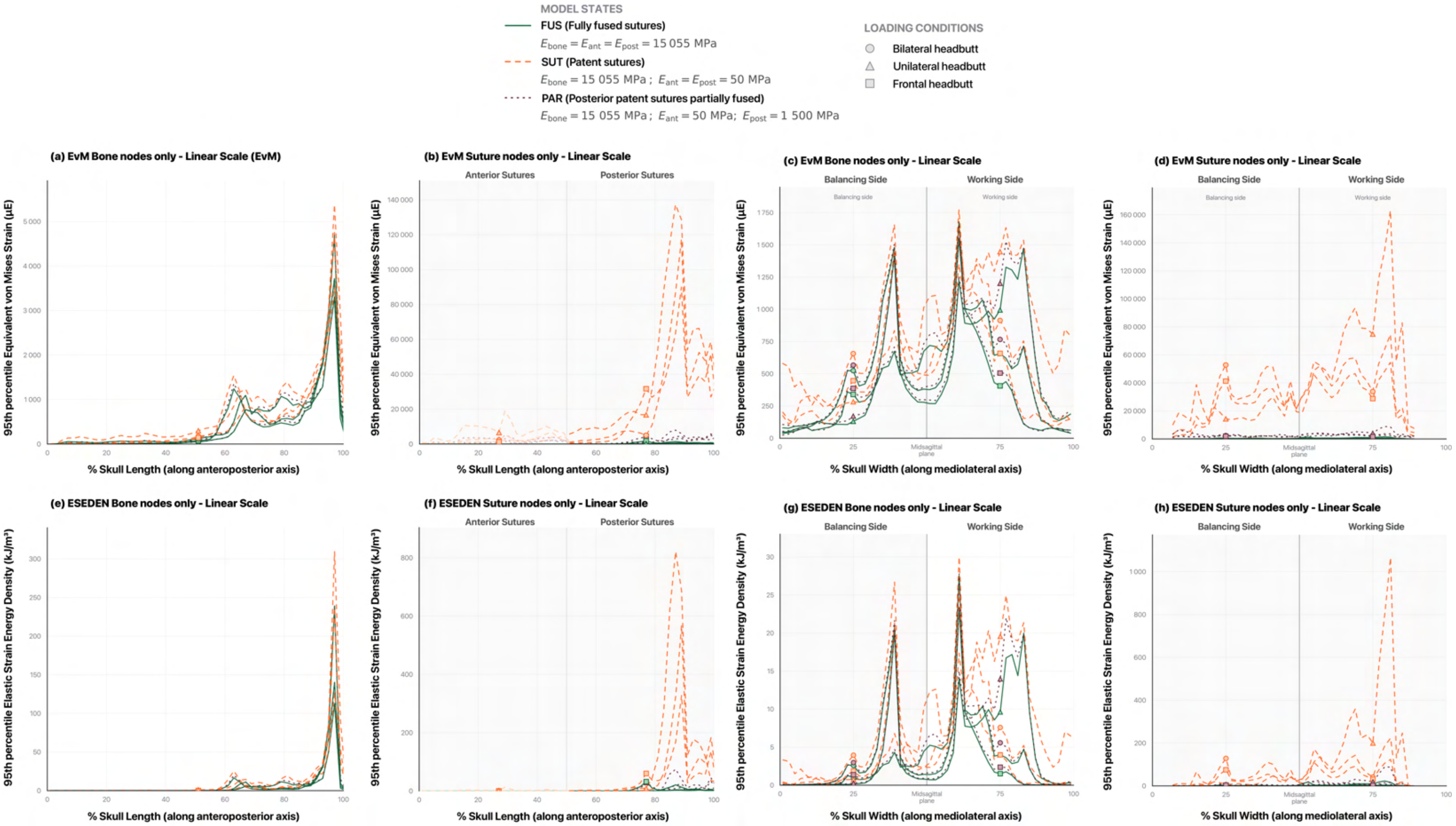


**Figure S3.** Linear plots of (a-d) 95th percentile equivalent von Mises ($\varepsilon_{vM}$), and (e-h) 95th percentile elastic strain energy density for (a,c,e,g) bone elements, and (b,d,f,h) suture elements only, along % skull length in the anteroposterior axis and % skull width in the mediolateral axis.

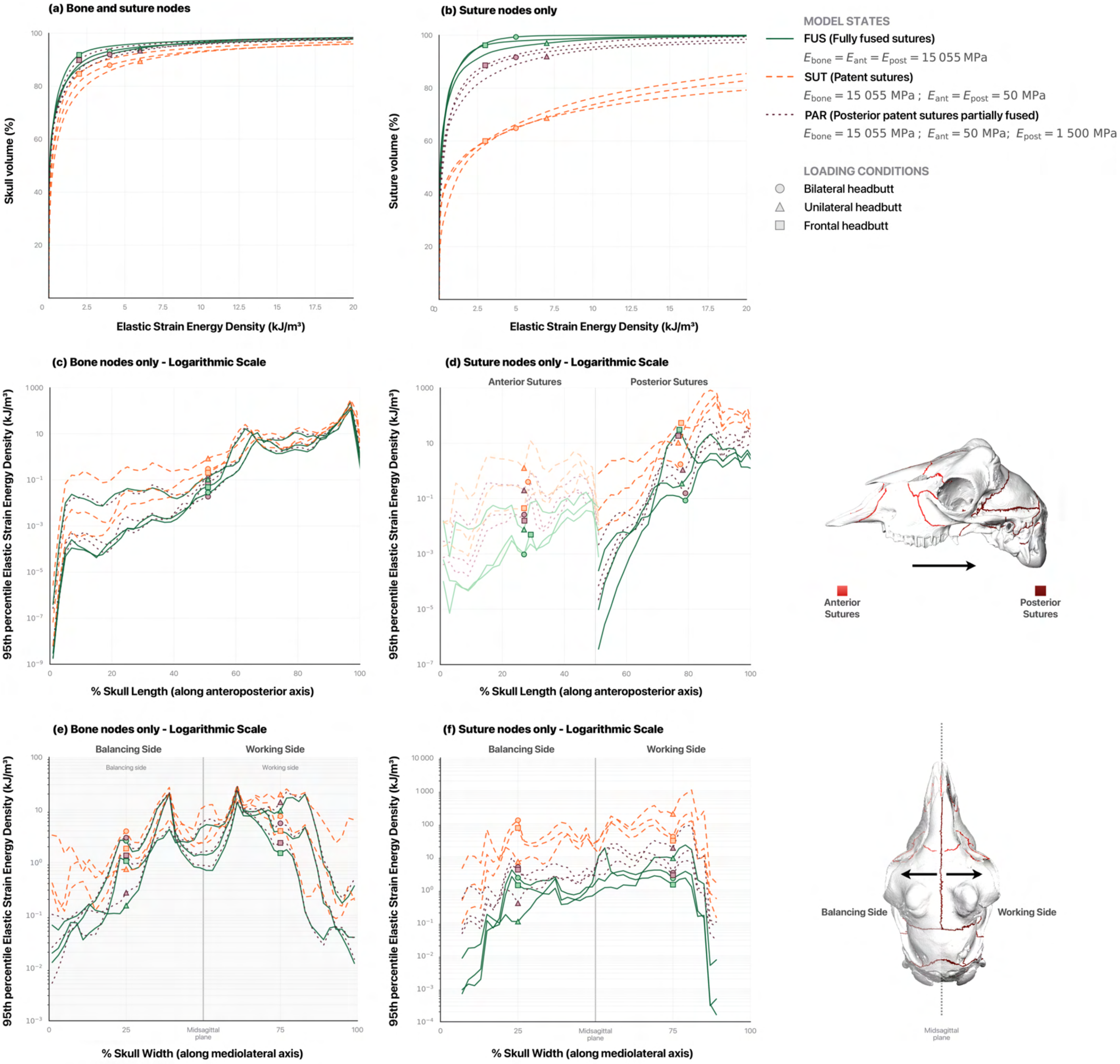


**Figure S4.** Elastic strain energy density distributions among patent-suture (SUT), partially fused (PAR) and fully fused (FUS) models. Cumulative strain energy density distribution for (a) bone and suture elements, and (b) suture elements only, expressed as percentage of volume. 95th percentile strain energy density along the anteroposterior axis for (c) bone and (d) sutures, and mediolateral axis for (e) bone and (f) sutures.
